# Gestational Estrogen Suppression Alters Serine Racemase Expression in the Nonhuman Primate Placenta and Developing Fetal Brain

**DOI:** 10.64898/2026.11.30.767447

**Authors:** Sahar Khoshravesh, Anguo Liu, Graham W Aberdeen, Irina Burd, Robin Roychaudhuri

## Abstract

Gestational estrogen availability contributes to placental function and fetal brain development, yet its association with D-amino acid metabolism remains poorly understood. Serine racemase (SR) produces D-serine, an endogenous N-methyl-D-aspartate receptor co-agonist involved in neuronal signaling and neurodevelopment. Using a nonhuman primate model, we investigated whether suppression of endogenous estrogen synthesis alters SR expression in the placenta and developing fetal brain. Pregnant baboons received letrozole, letrozole with estradiol (E2) replacement, or no treatment during the second half of gestation. SR expression and localization were assessed in placenta and fetal prefrontal cortex by Western blotting and immunofluorescence. Letrozole increased SR protein abundance in the placenta (3.1-fold) and fetal prefrontal cortex (3.5-fold). E2 replacement attenuated placental SR expression by both methods. In the fetal brain, E2 replacement reduced SR-positive area by immunofluorescence, whereas SR protein abundance did not differ significantly between the letrozole and letrozole + E2 groups by Western blotting. SR was detected in CK7-positive trophoblasts and in neuronal, astrocytic, and vascular compartments of the fetal cortex. These findings show that gestational estrogen suppression is associated with increased SR expression in the primate placenta and developing fetal brain. Whether these changes alter D-amino acid metabolism or fetal neurodevelopment remains to be determined.

## Introduction

The placenta regulates the fetal environment by integrating maternal endocrine, metabolic, and immune signals essential for fetal growth and neurodevelopment (1–3). In humans and nonhuman primates, placental estrogen synthesis depends largely on the aromatization of androgen precursors, including fetal dehydroepiandrosterone sulfate (3, 4). Estrogens influence placental physiology and fetal brain development, yet the molecular pathways linking gestational estrogen availability to these processes remain incompletely understood (1, 5, 6). Disruption of estrogen availability during gestation may therefore alter signaling in both the placenta and the developing fetal brain (2, 6–8). However, the molecular pathways through which gestational estrogen availability influences placental and fetal brain development remain incompletely understood (3, 6, 8).

Serine racemase (SR) is a pyridoxal-5′-phosphate–dependent enzyme that catalyzes the conversion of L-serine and L-cysteine to D-serine and D-cysteine, respectively (9, 10). D-serine functions as an endogenous co-agonist of N-methyl-D-aspartate receptors (NMDARs), contributing to neuronal development and synaptic plasticity (11). Beyond NMDAR signaling, SR regulates neural stem cell proliferation and adult neurogenesis through pathways involving lipid metabolism, while D-cysteine modulates neural progenitor proliferation during brain development (10, 12).

Although SR expression has been documented in human placenta (13), its cellular distribution in the primate placenta and regulation by gestational estrogens remain poorly understood.

Nonhuman primates provide translational models of pregnancy and fetal neurodevelopment owing to their physiological similarities to humans (14–16). Previous studies in baboons demonstrated that estradiol (E2) influences fetal neuronal responses and that gestational estrogen suppression increases placental Hofbauer cell abundance and inflammatory signaling (17, 18). Furthermore, inflammatory stimuli can induce SR expression in microglia (19, 20), suggesting a potential link between estrogen-dependent placental immune regulation and SR expression. However, whether gestational estrogen availability regulates SR in the placenta and developing fetal brain remains unknown.

Here, we investigated SR expression and cellular localization in the placenta and fetal prefrontal cortex using a baboon model of gestational estrogen suppression. Pregnant baboons received the aromatase inhibitor letrozole, with or without E2 replacement, during the second half of gestation (21). We hypothesized that gestational estrogen suppression alters SR expression in both the placenta and fetal brain and that E2 replacement attenuates these effects, identifying SR as a potential estrogen-responsive component of the developing placenta–brain axis.

## Results

### Gestational Estrogen Suppression Increases Placental SR Expression

We investigated whether maternal E2 suppression alters placental SR expression. Western blot analysis demonstrated increased SR protein abundance following E2 suppression. SR protein expression increased by 3.06-fold in the letrozole group compared with controls (P < 0.01). E2 replacement reduced SR expression to 0.27-fold of the letrozole level (P < 0.001), and SR expression in the letrozole + E2 group did not differ significantly from controls (Figure 1, B and C).

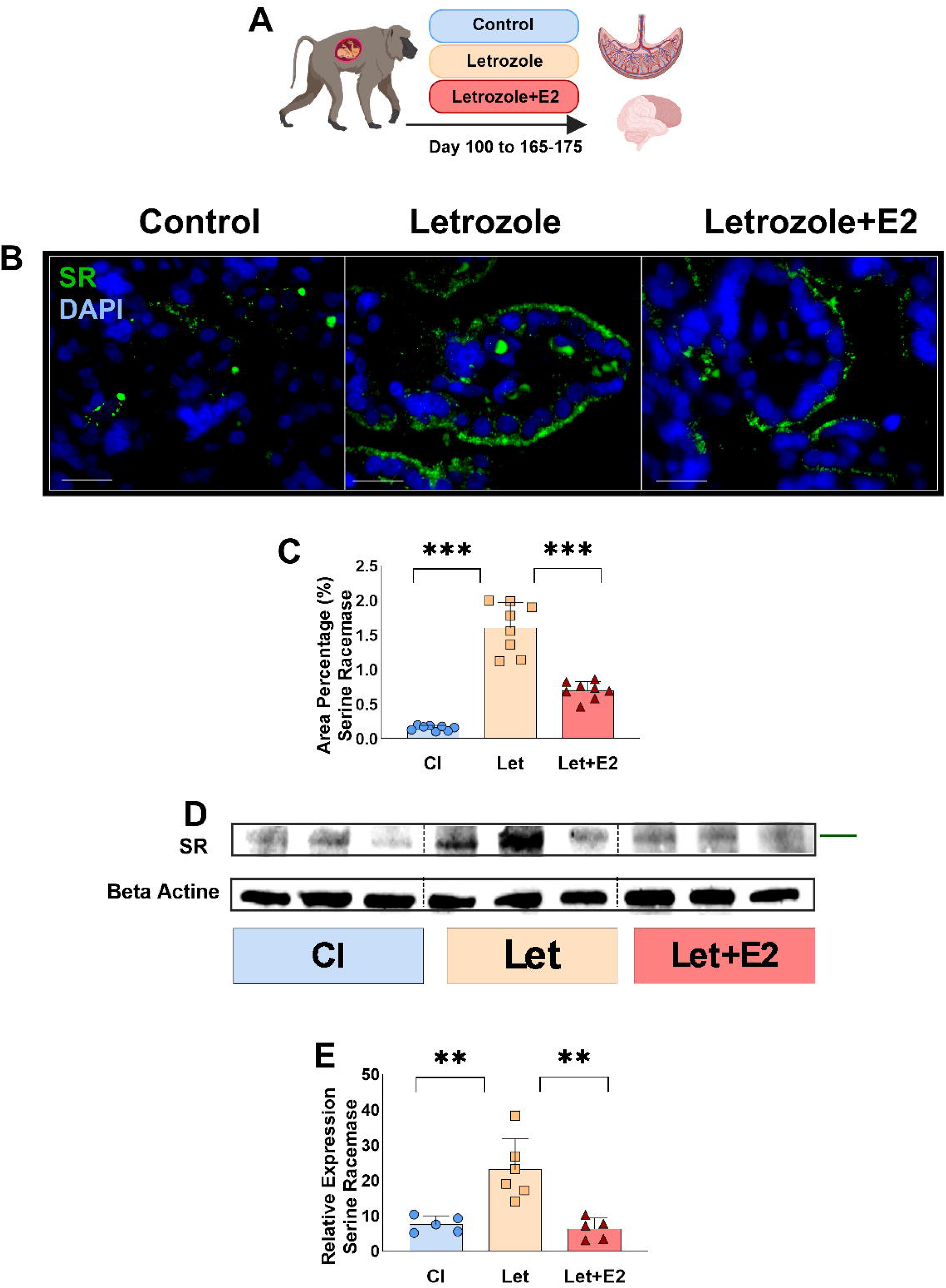

We next assessed SR expression by immunofluorescence. SR-positive area increased 14.2-fold in the letrozole group compared with controls (P < 0.0001). E2 replacement reduced SR-positive area to 0.39-fold of the letrozole level (P < 0.0001) (Figure 1, D and E). Together, these findings show increased placental SR protein abundance and SR-positive tissue area after gestational aromatase inhibition, with significant attenuation after E2 replacement by both methods. Mean SR signal intensity within SR-positive regions was also higher in the letrozole group than in controls (76.6 ± 2.2 vs 61.3 ± 1.3; P < 0.0001) and was lower after E2 replacement (62.1 ± 5.5; P < 0.0001) (Supplemental Figure 3A).

### Gestational Estrogen Suppression Increases SR Expression in the Fetal Prefrontal Cortex

We next examined whether gestational estrogen suppression was associated with changes in SR expression in the fetal prefrontal cortex. Western blot analysis demonstrated increased SR protein abundance following E2 suppression. SR protein expression increased by 3.50-fold in the letrozole group compared with controls (P < 0.01). SR expression in the letrozole + E2 group did not differ significantly from either the control or letrozole group (Figure 2, A and B).

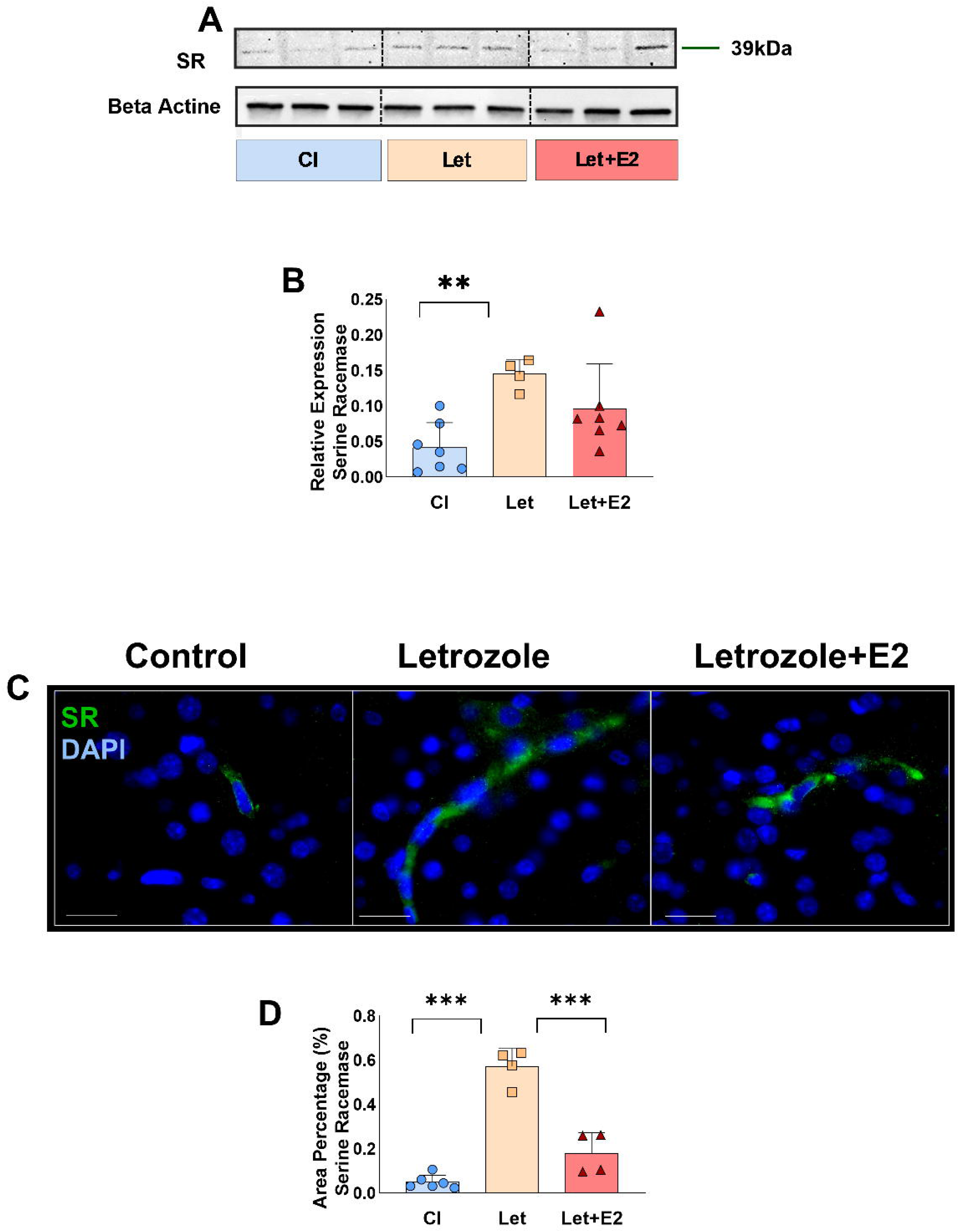

We next assessed SR expression by immunofluorescence in layer III of the fetal prefrontal cortex. SR-positive area increased 13.6-fold in the letrozole group compared with controls (P < 0.0001). E2 replacement reduced SR-positive area to 0.27-fold of the letrozole level (P < 0.0001) (Figure 2, C and D). Together, these findings demonstrate increased fetal prefrontal cortical SR expression following gestational estrogen suppression. E2 replacement significantly attenuated the increase in SR-positive area detected by immunofluorescence, whereas the letrozole and letrozole + E2 groups did not differ significantly in SR protein abundance by Western blot analysis. In contrast to the placenta, mean SR signal intensity within SR-positive regions did not differ between control and letrozole-treated animals (60.4 ± 2.8 vs 59.4 ± 1.6; P > 0.99) (Supplemental Figure 3B), indicating that the increase in fetal brain SR immunoreactivity reflected a greater extent of SR-positive tissue rather than higher signal intensity. The four letrozole-treated pregnancies from which fetal brain tissue was available did not differ from the remaining letrozole-treated pregnancies in placental SR-positive area (1.99% ± 0.47% vs 1.65% ± 0.21%; P = 0.26), placental SR protein abundance (20.98 ± 5.11 vs 25.17 ± 12.37 arbitrary units; P = 0.63), or gestational age at delivery (165.5 ± 1.3 vs 165.5 ± 1.0 days; P > 0.99), and fetal sex distribution was identical in the two subsets (2 male and 2 female), indicating that the pregnancies contributing fetal brain tissue were representative of the larger letrozole-treated cohort.

### SR Localization in Placental Cellular Compartments

To characterize the cellular distribution of SR in the placenta, we performed co-immunofluorescence staining in human and baboon placental villi. SR immunoreactivity overlapped with cytokeratin-7 (CK7)-positive trophoblasts in both species (Figure 3, A and B). SR also showed apparent overlap with vimentin-positive structures within the villous core (Figure 3, C and D) and with glucose transporter 1 (GLUT1)-positive structures (Figure 3, E and F). These observations demonstrate SR immunoreactivity in CK7-positive trophoblasts and vimentin-positive and GLUT1-positive compartments of placental villi. The human placental observations were obtained from a single term specimen and were included as a representative localization reference.

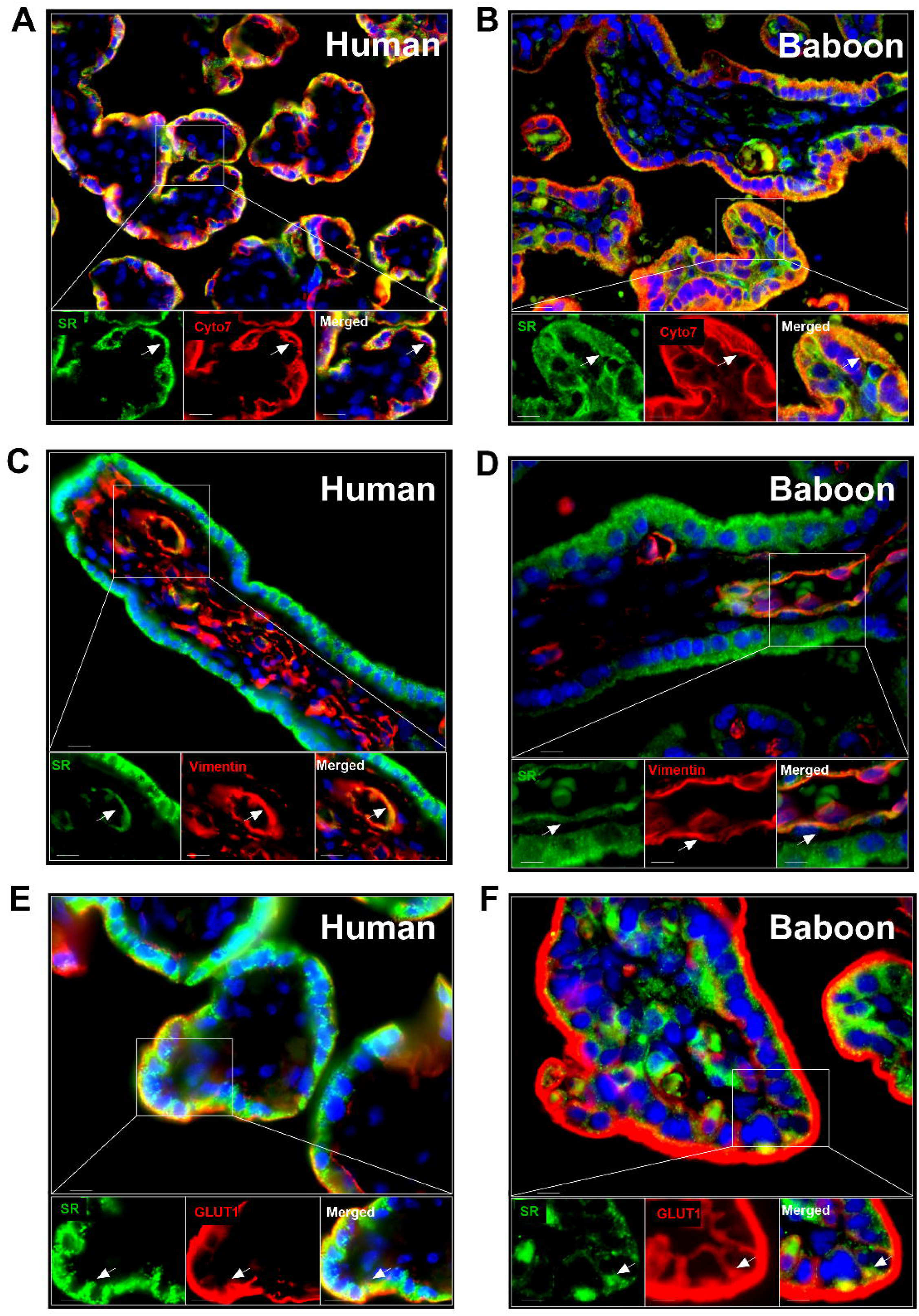

We additionally examined SR localization relative to ionized calcium-binding adaptor molecule 1 (IBA1)-positive Hofbauer cells. SR-positive cells were observed near IBA1-positive cells but showed no apparent colocalization with IBA1 (Supplemental Figure 1), suggesting that placental SR expression did not show detectable overlap with IBA1-positive Hofbauer cells under the imaging conditions used.

### SR Localizes in Neuronal, Astrocytic, and Vascular Compartments of the Fetal Prefrontal Cortex

We characterized SR’s cellular distribution in layer III of the fetal baboon prefrontal cortex. SR immunoreactivity overlapped with doublecortin (DCX)-positive structures, consistent with SR expression in immature neuronal populations (Figure 4A). SR also showed apparent overlap with glial fibrillary acidic protein (GFAP)-positive astrocytic structures (Figure 4B) and CD34-positive vascular structures (Figure 4C).

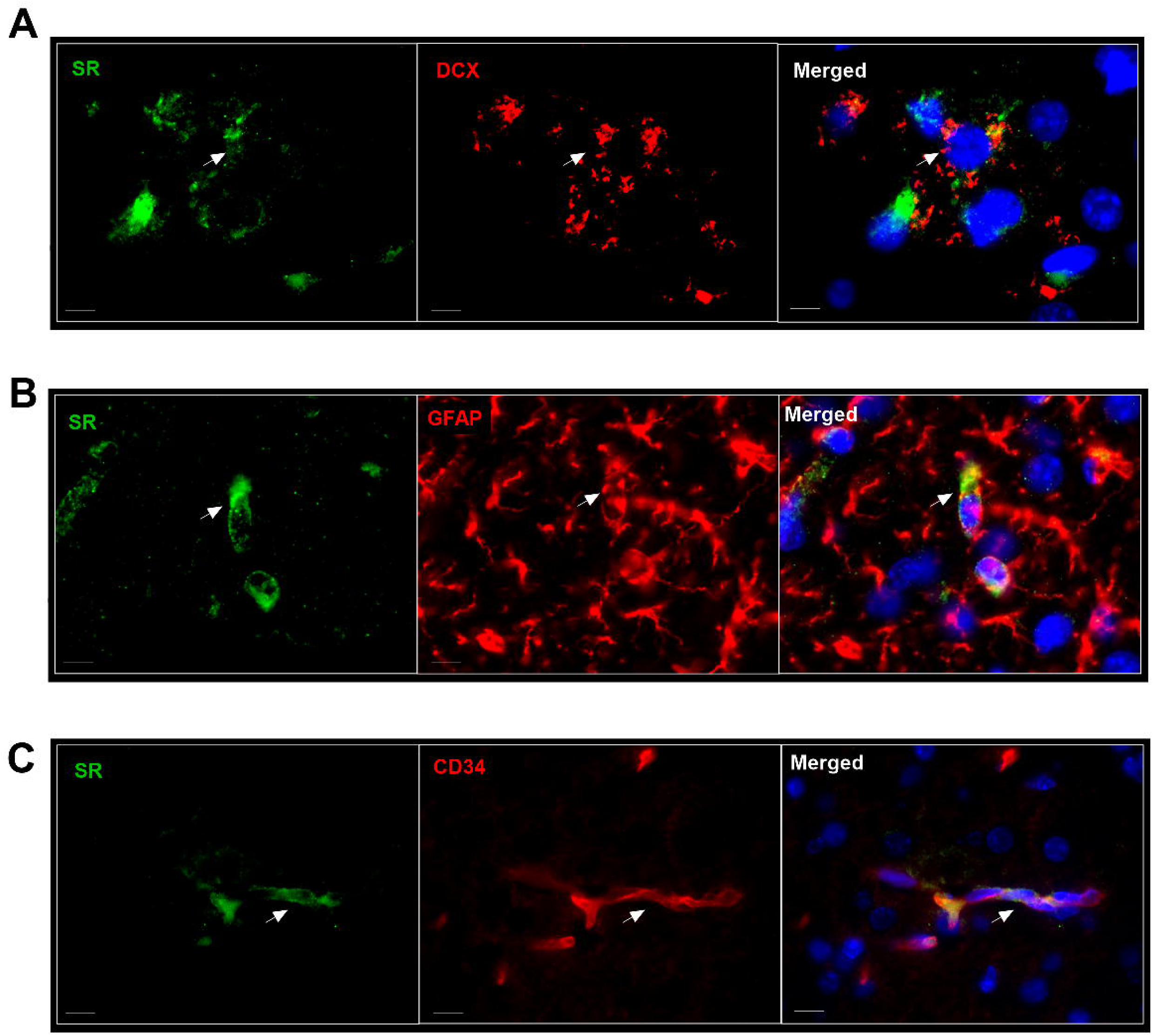

To examine the spatial relationship between SR and microglia, we assessed SR immunoreactivity relative to IBA1. SR-positive cells were observed adjacent to IBA1-positive microglia but showed no apparent overlap with IBA1 (Supplemental Figure 2). These observations suggest that SR is distributed across neuronal, astrocytic, and vascular compartments of the developing fetal prefrontal cortex, while no apparent overlap with IBA1-positive microglia was observed under the imaging conditions used.

## Discussion

The present study identifies gestational estrogen availability as an important determinant of serine racemase (SR) expression in the nonhuman primate (NHP) placenta and developing fetal prefrontal cortex. Experimental suppression of estrogen synthesis increased SR expression in both tissues, whereas estradiol (E2) replacement attenuated these responses, albeit to different extents depending on tissue and analytical method. To our knowledge, this is the first demonstration that gestational estrogen manipulation is associated with altered SR expression across both placental and fetal brain compartments in a non-human primate model. These findings extend the biological significance of SR beyond its established functions in the central nervous system and identify a previously unexplored relationship between maternal–fetal endocrine regulation and D-amino acid metabolism during primate development.

Estrogens orchestrate multiple aspects of placental function and fetal nervous system development, influencing cellular differentiation, metabolic homeostasis, and inflammatory responses (1, 5, 6). The marked increase in SR following aromatase inhibition, together with attenuation following E2 replacement, supports an association between gestational estrogen availability and SR expression in both tissues. This is consistent with evidence that E2 can modulate SR expression, although the direction of this effect may be context- and cell-type-dependent (22). Importantly, aromatase inhibition not only reduces estrogen synthesis but may also alter androgen availability and broader steroid metabolism. Thus, the observed SR upregulation may arise through direct estrogen receptor–dependent transcriptional mechanisms or indirectly through changes in metabolic activity, cellular differentiation, or inflammatory signaling. The ability of E2 replacement to attenuate SR expression strengthens the association with estrogen availability but does not establish direct transcriptional regulation. Defining the contribution of estrogen receptor signaling to SR expression will be an important next step in understanding how endocrine cues regulate amino acid metabolism during gestation.

The parallel increase in SR expression in the placenta and fetal prefrontal cortex is particularly noteworthy because these tissues occupy distinct but physiologically interconnected compartments of the developing maternal–fetal system. The placenta integrates endocrine, metabolic, and immune signals that influence the fetal environment, while the fetal brain undergoes extensive neuronal differentiation and circuit formation. Separately, SR expression has been documented in the developing human fetal brain (23). Our findings extend these observations by demonstrating that reduced gestational estrogen availability is accompanied by increased SR expression in both placental and fetal neural tissues. This coordinated response raises the possibility that SR-dependent amino acid metabolism represents an endocrine-sensitive component of the developing placenta–brain axis. Nevertheless, whether the placental and cerebral responses are mechanistically coupled or reflect independent adaptations to the altered endocrine environment remains unresolved.

The cellular distribution of SR provides additional insight into its potential developmental functions. SR immunoreactivity was detected in placental and fetal cortical compartments, including regions adjacent to IBA1-positive Hofbauer cells and microglia. Although SR and IBA1 did not exhibit apparent colocalization under the imaging conditions employed, this observation does not exclude SR expression in these immune populations. Detection may be influenced by antibody sensitivity, cellular maturation, and imaging resolution, while apparent overlap in two-dimensional images cannot establish intracellular colocalization. Nevertheless, the spatial proximity of SR immunoreactivity to resident immune cells is of interest given the established involvement of SR in neuroinflammatory responses. In the CNS, inflammatory stimuli, including lipopolysaccharide and amyloid-β, have been reported to induce SR expression in activated microglia (19, 20), and SR has also been detected in reactive astrocytes under inflammatory conditions (24). Our previous studies in this baboon model demonstrated that gestational estrogen suppression increases placental Hofbauer cell abundance and inflammatory signaling (18), raising the possibility that the concomitant upregulation of SR reflects an estrogen-sensitive immunometabolic response that may influence placental homeostasis and the developing fetal environment. Whether inflammatory signaling contributes directly to SR induction, and which cellular populations account for the treatment-associated increase, require further investigation.

The potential functional significance of increased SR expression extends beyond its established role in glutamatergic neurotransmission. SR catalyzes the conversion of L-serine to D-serine, an endogenous co-agonist of N-methyl-D-aspartate receptors (NMDARs) that contribute to neuronal maturation and synaptic plasticity (25, 26). During fetal cortical development, changes in D-serine availability could influence NMDAR-dependent signaling pathways involved in neuronal differentiation, synapse formation, and circuit maturation. However, SR enzyme abundance does not necessarily predict D-serine production because enzyme activity is regulated by substrate availability, cofactors, post-translational mechanisms, and cellular metabolic state. Moreover, local D-serine concentrations depend on transport and degradation pathways. Thus, although increased SR expression suggests the potential for altered D-serine metabolism, its consequences for NMDAR signaling remain to be established.

Emerging evidence further indicates that SR participates in developmental processes independent of its canonical NMDAR-associated function. SR deficiency alters neural stem cell proliferation and adult neurogenesis through mechanisms involving lipid metabolism (12), while SR-dependent production of D-cysteine has been implicated in regulating neural progenitor proliferation during brain development (10). These findings broaden the potential developmental significance of SR and suggest that changes in its expression may influence multiple metabolic and signaling pathways. In this context, the observed increase in fetal cortical SR following estrogen suppression raises the possibility of altered D-amino acid homeostasis during a critical period of neuronal maturation. Whether these changes affect progenitor dynamics, neuronal differentiation, or metabolic adaptation remains unknown. Direct measurements of D-serine, D-cysteine, and SR enzymatic activity will be essential to determine whether increased SR expression translates into altered D-amino acid metabolism.

The placental findings are equally intriguing. Although SR expression has previously been demonstrated in human placenta, and placental D-serine synthesis and transport have been proposed (13), its physiological significance remains poorly defined. Our findings establish that placental SR expression is responsive to experimental manipulation of the gestational estrogen environment in a primate model. Given the placenta’s central role in regulating fetal nutrient availability and metabolic signaling, estrogen-associated changes in SR expression could potentially influence local amino acid metabolism and the composition of metabolites available to the fetus. However, the present study does not establish placental D-amino acid production, transplacental transport, or altered fetal exposure. Future investigations integrating placental SR activity with stereospecific measurements of D-serine and D-cysteine in placental tissue and maternal–fetal circulation could determine whether estrogen-dependent changes in SR expression have consequences for fetal amino acid availability.

The magnitude and pattern of SR responses also provide insight into the complexity of estrogen-associated regulation. In the fetal prefrontal cortex, Western blotting and immunofluorescence consistently demonstrated increased SR following estrogen suppression. E2 replacement significantly reduced SR-positive area by immunofluorescence, whereas Western blot measurements in the replacement group did not differ significantly from either controls or letrozole-treated animals. This divergence likely reflects differences in analytical sensitivity, tissue heterogeneity, and the biological features captured by each method. Immunofluorescence identifies spatially distributed SR-positive regions, whereas Western blotting measures total protein abundance in tissue homogenates. Furthermore, the threshold-based SR-positive area does not directly quantify total protein expression. The low baseline SR-positive area in control tissues may therefore contribute to the substantially larger proportional increases observed by immunofluorescence (14.2- and 13.6-fold) compared with Western blotting (3.06- and 3.50-fold). In the placenta, E2 replacement significantly reduced SR expression by both methods, and Western blot values were no longer significantly different from controls. However, the absence of a statistically significant difference does not establish complete normalization. Residual effects may reflect incomplete restoration of fetal E2 concentrations, which remain below untreated levels following letrozole plus E2 treatment in this model (27). Collectively, these findings indicate that SR responds to gestational estrogen manipulation in both tissues, while the extent of reversal by E2 replacement is tissue- and assay-dependent.

A major strength of this study is the use of an established NHP model that closely reflects key features of human placental endocrinology and fetal brain development. Parallel examination of the placenta and fetal prefrontal cortex provides a broader developmental perspective than studies restricted to either compartment. Moreover, the inclusion of an E2-replacement group strengthens the interpretation that altered estrogen availability contributes to the observed SR responses. These features provide an experimental foundation for investigating endocrine regulation of D-amino acid metabolism during primate gestation.

Several limitations warrant consideration. First, tissues were collected at a single late-gestation time point, precluding determination of the temporal onset of SR upregulation and its relationship to changes in placental inflammation or fetal neural development. Second, cellular localization was assessed primarily through qualitative analysis of two-dimensional widefield immunofluorescence images. Third, the study did not measure SR enzymatic activity, D-serine or D-cysteine concentrations, or downstream NMDAR signaling, limiting interpretation of the functional consequences of SR upregulation. Fourth, relatively small and unequal sample sizes, particularly for fetal brain analyses, may have reduced statistical precision. Although both male and female fetuses were included, the study was not powered to resolve sex-dependent responses. Variation in gestational age at collection may also influence SR expression during this period of rapid development. In addition, the absence of a vehicle-treated control group prevents complete exclusion of vehicle-related effects. Finally, because aromatase inhibition alters the broader steroid environment, the present design cannot distinguish direct estrogen receptor–mediated regulation from indirect endocrine or metabolic effects. Establishing whether SR contributes causally to placental or fetal neural phenotypes will require targeted manipulation of SR expression or activity.

In conclusion, this study identifies a previously unrecognized association between gestational estrogen availability and SR expression in the NHP placenta and developing fetal prefrontal cortex. The parallel increase in SR following estrogen suppression, together with its attenuation by E2 replacement, positions SR as a candidate endocrine-responsive enzyme at the interface of placental physiology and fetal neurodevelopment. By extending the investigation of SR into the primate maternal–fetal environment, these findings provide a foundation for determining whether gestational endocrine perturbations influence D-amino acid metabolism and its potential contribution to fetal brain development.

## Methods

### Sex as a biological variable

This study included placental and fetal brain tissues from male and female fetuses. Because of the limited sample sizes inherent to this NHP study, the study was not powered to detect fetal sex differences; therefore, fetal sex was not included as a variable in the primary statistical analyses. Table 1 provides the fetal sex distribution by experimental group and assay type. Exploratory sex-stratified plots of the immunofluorescence data are provided in Supplemental Figure 4. Exact sample sizes per panel varied because of tissue availability and are reported in the corresponding figure legends.

### Animals

Sexually mature female baboons (Papio anubis) were originally obtained from the Southwest National Primate Research Center in San Antonio, Texas. Animals were housed individually in spacious primate cages within climate-controlled rooms under a 12-hour light/dark cycle. Animals were fed standard primate chow (Teklad Primate Diet 2050; Envigo, Frederick, MD) twice daily, supplemented with fresh fruit and vitamins, and provided water ad libitum. For breeding, regularly cycling females were paired with males for 5 days during the estimated ovulatory phase, as determined by menstrual cycle records and characteristic patterns of external sex skin turgescence. Pregnancy was confirmed by ultrasound.

Pregnant baboons were assigned to one of three treatment groups: untreated controls; animals receiving letrozole (115 µg/kg body weight/day; Novartis Pharma AG, Basel, Switzerland), administered subcutaneously in 1.0 mL sesame oil from gestational day 100 through days 163–167; or animals receiving both letrozole (115 µg/kg/day) and E2 benzoate, administered at 25 µg/kg/day beginning on gestational day 100 and increased to 115 µg/kg/day from gestational day 120 through days 163–167 in 1.2 mL sesame oil. Term gestation in the baboon is approximately 184 days. Using this treatment protocol, letrozole reduces maternal peripheral serum E2 to <0.1 ng/mL within 2 days of treatment onset, whereas E2 benzoate co-administration maintains a pattern of rising maternal serum E2 similar to that of untreated animals; at delivery, fetal serum E2 is reduced by approximately 95% with letrozole and partially restored with E2 replacement (27).

On gestational days 163–167, placentas and fetuses were delivered by cesarean section under isoflurane anesthesia. After removal of the fetal and maternal membranes, fetuses were immediately euthanized by intravenous pentobarbital injection (100 mg/kg body weight). Placental and fetal prefrontal cortex tissues were collected and either fixed in 10% formalin for paraffin embedding or snap-frozen in liquid nitrogen for subsequent protein analysis.

Fetal prefrontal cortex tissue was dissected using external sulcal landmarks. The principal sulcus was used to identify the junction of the superior, inferior, and spur limbs of the arcuate sulcus, and tissue anterior to this junction was collected as prefrontal cortex. This sampling approach did not encompass the complete prefrontal cortex.

### Sample collection

#### Human placental samples

Human placental tissue used for SR localization was determined by the University of Maryland, Baltimore Human Research Protections Office, not to constitute human subjects’ research. One placenta from a term pregnancy was included. Placental villous tissue was collected following delivery, fixed in 4% paraformaldehyde, processed for paraffin embedding, sectioned at 6 μm, and mounted on positively charged slides (Fisher Scientific). The human placental sample was used solely as a positive control for SR localization and was not included in the baboon treatment-group comparisons.

#### Archived baboon tissues

Placental and fetal prefrontal cortex tissues were selected from archived specimens generated in previously published studies using this NHP model (21). Each biological replicate represented tissue from a distinct fetus and pregnancy. Tissue availability varied across assays; therefore, final sample sizes differed by experimental approach and are reported in the corresponding figure legends. These tissues had not previously been stained or analyzed for SR. All paraffin-embedded placental specimens provided for this study were included in immunofluorescence analyses. Fetal brain analyses used tissue from the same pregnancies as the placental analyses where available, and some dams contributed separate pregnancies to more than one treatment group. The pregnancies included in each assay, with fetal sex and gestational age at delivery, are listed in Supplemental Table 3. Western blot analyses included all frozen placental and fetal brain specimens available to our laboratory. Paraffin-embedded placental and fetal prefrontal cortex tissues were sectioned at 6 μm and mounted on positively charged slides (Fisher Scientific). Snap-frozen specimens were used for Western blot analysis.

#### Western blot analysis

Tissue lysates were prepared using RIPA lysis buffer (Sigma-Aldrich) supplemented with protease inhibitor cocktail (Sigma-Aldrich) and phosphatase inhibitor cocktail 2 (Sigma-Aldrich). Homogenized tissue samples were incubated on ice for 15 minutes and centrifuged at 14,000 rpm for 20 minutes at 4°C. The resulting supernatants were collected for further analysis.

Protein concentrations were determined using the Pierce Dilution-Free Rapid Gold BCA Protein Assay Kit (Thermo Fisher Scientific, Waltham, MA; Cat. No. A55860). Forty micrograms of total protein were mixed with 2× Laemmli sample buffer (Bio-Rad; Cat. No. 1610737) and β-mercaptoethanol, denatured at 95°C for 5 minutes, and separated by SDS-PAGE using 4%–15% precast polyacrylamide gels (Bio-Rad).

Proteins were transferred to nitrocellulose membranes (Bio-Rad) using a Trans-Blot Turbo semi-dry transfer system (Bio-Rad). Membranes were blocked with StartingBlock Blocking Buffer (Thermo Fisher Scientific; Cat. No. 37538) for 1 hour at room temperature and incubated overnight at 4°C with primary antibody against SR (Supplemental Table 1).

Membranes were washed four times for 10 minutes each with TBST containing 20 mM Tris-HCl, 150 mM NaCl, and 0.1% Tween-20 (pH 7.6), followed by incubation with the appropriate horseradish peroxidase-conjugated secondary antibody (Supplemental Table 1) for 1 hour at room temperature. Membranes were then washed four additional times with TBST.

Immunoreactive bands were visualized using Pierce ECL Western Blotting Substrate (Thermo Fisher Scientific; Cat. No. 34075). β-Actin was used as a loading control. Membranes were imaged using a ChemiDoc XRS+ imaging system (Bio-Rad), and densitometric analysis was performed using Image Lab software (Bio-Rad). SR expression was normalized to β-actin, and the plotted values are SR/β-actin densitometric ratios; fold changes reported in the Results were calculated relative to the control group mean. Full unedited blot images for all cropped blots are provided in a separate file.

#### Immunofluorescence

Paraffin-embedded placental and fetal brain sections were deparaffinized before immunofluorescence staining. Placental and fetal brain sections were stained separately using the same general protocol. Antigen retrieval was performed by heating sections in citrate buffer (pH 6; Vector Laboratories; Cat. No. H-3300-250) for 20 minutes. After rinsing with PBS, sections were permeabilized and blocked in PBS containing 0.05% Triton X-100 and 10% normal goat serum (Invitrogen; Cat. No. 50197Z) for 30 minutes.

Sections were incubated overnight at 4°C with primary antibodies against SR and cell-type markers appropriate to each tissue. Placental markers include CK7 (trophoblast), vimentin (stromal/mesenchymal marker), and GLUT1. Fetal prefrontal cortex markers include DCX (immature neurons), GFAP (astrocytes), and CD34 (vascular endothelium). IBA1 was used as a marker of placental macrophages (Hofbauer cells) and fetal brain microglia. Antibody information is provided in Supplemental Table 1.

The following day, sections were rinsed with PBS and incubated with appropriate secondary antibodies (Supplemental Table 1) at a 1:500 dilution for 3 hours at room temperature. DAPI (Roche; Cat. No. 10236276001) was used for nuclear counterstaining. Sections were mounted using Fluoromount-G (eBioscience; Cat. No. 00-4958-02). Negative controls were performed by omission of the primary antibody.

Immunofluorescence images were acquired using a Zeiss Axioplan 2 microscope (Jena, Germany) at 40× or 100× magnification. For fetal brain analyses, images were acquired from cortical layer III, identified on the basis of cytoarchitectural features including neuronal density, soma size, and laminar organization (28, 29). For quantitative analysis of SR expression in the placenta and fetal prefrontal cortex, ten randomly selected fields were acquired from each biological sample using consistent exposure settings within each staining experiment. Fluorescence thresholds were established using negative-control sections and held constant within each staining experiment. No background subtraction was applied; SR-positive area was defined by the fixed threshold. Investigators were blinded to experimental groups during image acquisition, thresholding, and quantification. Image analysis was performed using ImageJ software (version 1.54p; National Institutes of Health, Bethesda, MD). In the placenta, SR-positive area was expressed as a percentage of the villous tissue area measured in the same field; in the fetal prefrontal cortex, SR-positive area was expressed as a percentage of the total imaged field. Mean SR signal intensity was recorded as the mean gray value within the SR-positive region of each field. The mean of the ten fields from each sample was used as a single biological replicate for statistical analysis.

## Statistics

Statistical analyses were performed using GraphPad Prism version 10.2.3 (GraphPad Software). Each fetus/pregnancy was considered one biological replicate and the unit of statistical analysis. For immunofluorescence analyses, values from ten images per biological sample were averaged to generate a single value for each biological replicate. Data are presented as mean ± SD. Group comparisons were performed using one-way ANOVA followed by Bonferroni-adjusted multiple-comparison testing. A P value < 0.05 was considered statistically significant. To assess whether the subset of letrozole-treated pregnancies from which fetal brain tissue was available was representative of the full letrozole-treated cohort, placental SR-positive area, placental SR protein abundance, and gestational age at delivery were compared between letrozole-treated pregnancies with and without available fetal brain tissue using unpaired t tests with Welch’s correction, and fetal sex distribution was compared descriptively.

Potential outliers were assessed post hoc using two methods, ROUT (Q = 1%) and Grubbs’ test (α = 0.05). No values met the exclusion criteria by both methods, and all data points were retained in the final analysis. F statistics, degrees of freedom, and adjusted pairwise P values for the one-way ANOVA analyses are reported in Supplemental Table 2. Mean differences with 95% confidence intervals for each pairwise comparison are also reported in Supplemental Table 2.

## Study approval

The use of baboons in this study was approved by the Institutional Animal Care and Use Committees (IACUC) of the University of Maryland School of Medicine and Eastern Virginia Medical School in accordance with the National Institutes of Health Guide for the Care and Use of Laboratory Animals.

The use of human placental tissue for SR localization was determined by the University of Maryland, Baltimore Human Research Protections Office, not to constitute human subject research. The human placental sample was used solely as a positive control and was not included in the baboon treatment-group comparisons.

## Data availability

The data underlying this study are available within the article and its supplemental materials. A Supporting Data Values XLS file containing the underlying values for all quantitative figure panels is provided with the manuscript.

## Author Contributions

R.R., G.W.A., I.B., and S.K. conceived the study and designed the experiments. S.K., A.L., and G.W.A. conducted the experiments. S.K. and I.B. performed data analysis and graphing. The manuscript was written by S.K., R.R., and I.B., with review and editing contributions from R.R., G.W.A., and I.B. All authors reviewed and approved the final manuscript.

## Acknowledgments

The authors thank Novartis Pharma (Basel, Switzerland) for generously providing the aromatase inhibitor letrozole for this study.

## References

1. Robinson DP, Klein SL. Pregnancy and pregnancy-associated hormones alter immune responses and disease pathogenesis. Hormones and behavior. 2012;62(3):263–71.

2. Mathiesen L, Sandal D, Hammer IEM, Styrishave B, Knudsen LE. Models of Endocrine-Disrupting Effects: Human Placental Steroidogenesis. Basic & Clinical Pharmacology & Toxicology. 2025;137(2):e70073.

3. Berkane N, Liere P, Oudinet J-P, Hertig A, Lefevre G, Pluchino N, et al. From pregnancy to preeclampsia: a key role for estrogens. Endocrine reviews. 2017;38(2):123–44.

4. Parisi F, Fenizia C, Introini A, Zavatta A, Scaccabarozzi C, Biasin M, et al. The pathophysiological role of estrogens in the initial stages of pregnancy: molecular mechanisms and clinical implications for pregnancy outcome from the periconceptional period to end of the first trimester. Human reproduction update. 2023;29(6):699–720.

5. Wood CE, editor Estrogen in the fetus. Advances in Fetal and Neonatal Physiology: Proceedings of the Center for Perinatal Biology 40th Anniversary Symposium; 2014: Springer.

6. McCarthy MM. Estradiol and the developing brain. Physiological reviews. 2008;88(1):91–134.

7. Gore AC, Martien KM, Gagnidze K, Pfaff D. Implications of prenatal steroid perturbations for neurodevelopment, behavior, and autism. Endocrine Reviews. 2014;35(6):961–91.

8. Denley MC, Gatford NJ, Sellers KJ, Srivastava DP. Estradiol and the development of the cerebral cortex: an unexpected role? Frontiers in neuroscience. 2018;12:245.

9. Wolosker H, Blackshaw S, Snyder SH. Serine racemase: a glial enzyme synthesizing D-serine to regulate glutamate-N-methyl-D-aspartate neurotransmission. Proceedings of the National Academy of Sciences. 1999;96(23):13409–14.

10. Semenza ER, Harraz MM, Abramson E, Malla AP, Vasavda C, Gadalla MM, et al. D-cysteine is an endogenous regulator of neural progenitor cell dynamics in the mammalian brain. Proceedings of the National Academy of Sciences. 2021;118(39):e2110610118.

11. Mothet J-P, Parent AT, Wolosker H, Brady Jr RO, Linden DJ, Ferris CD, et al. D-serine is an endogenous ligand for the glycine site of the N-methyl-D-aspartate receptor. Proceedings of the National Academy of Sciences. 2000;97(9):4926–31.

12. Roychaudhuri R, Atashi H, Snyder SH. Serine Racemase mediates subventricular zone neurogenesis via fatty acid metabolism. Stem Cell Reports. 2023;18(7):1482–99.

13. Chen Z, Huang W, Srinivas SR, Jones CR, Ganapathy V, Prasad PD. Serine racemase and D-serine transport in human placenta and evidence for a transplacental gradient for D-serine in humans. Journal of the Society for Gynecologic Investigation. 2004;11(5):294–303.

14. Phillips KA, Bales KL, Capitanio JP, Conley A, Czoty PW, ‘t Hart BA, et al. Why primate models matter. American Journal of Primatology. 2014;76(9):801–27.

15. Tarantal AF, Noctor SC, Hartigan-O’Connor DJ. Nonhuman Primates in Translational Research. Annual Review of Animal Biosciences. 2022;10(Volume 10, 2022):441–68.

16. Coe CL, Lubach GR. Vital and vulnerable functions of the primate placenta critical for infant health and brain development. Frontiers in Neuroendocrinology. 2014;35(4):439–46.

17. Nuñez JL, Aberdeen GW, Albrecht ED, McCarthy MM. Impact of Estradiol on γ-Aminobutyric Acid- and Glutamate-Mediated Calcium Responses of Fetal Baboon (Papio anubis) Hippocampal and Cortical Neurons. Endocrinology. 2008;149(12):6433–43.

18. Khoshravesh S, Liu A, Shukla V, Babischkin J, Aberdeen GW, Pepe GJ, et al. Estrogen regulates placental immune processes in non-human primates. Biology of Reproduction. 2025:ioaf112.

19. Wu S, Barger SW. Induction of serine racemase by inflammatory stimuli is dependent on AP-1. Annals of the New York Academy of Sciences. 2004;1035(1):133–46.

20. Wu S-Z, Bodles AM, Porter MM, Griffin WST, Basile AS, Barger SW. Induction of serine racemase expression and D-serine release from microglia by amyloid β-peptide. Journal of neuroinflammation. 2004;1(1):2.

21. Pepe GJ, Lynch TJ, Albrecht ED. Regulation of baboon fetal ovarian development by placental estrogen: onset of puberty is delayed in offspring deprived of estrogen in utero. Biology of reproduction. 2013;89(6):132, 1-8.

22. Wang Y, Xu D, Zhao Y, Zhu H, Xiu X, Jiang H, et al. Age-and sex-specific regulation of serine racemase in the retina of an Alzheimer’s disease mouse. Investigative Ophthalmology & Visual Science. 2025;66(1):36-.

23. Hepner F, Pollak A, Ulfig N, Yae-Kyung M, Lubec G. Mass spectrometrical analysis of human serine racemase in foetal brain. Journal of neural transmission. 2005;112(6):805–11.

24. Balu DT, Pantazopoulos H, Huang CC, Muszynski K, Harvey TL, Uno Y, et al. Neurotoxic astrocytes express the d-serine synthesizing enzyme, serine racemase, in Alzheimer’s disease. Neurobiology of disease. 2019;130:104511.

25. Campanini B, Spyrakis F, Peracchi A, Mozzarelli A. Serine racemase: a key player in neuron activity and in neuropathologies. Front Biosci (Landmark Ed). 2013;18(3):1112–28.

26. Panatier A, Theodosis DT, Mothet J-P, Touquet B, Pollegioni L, Poulain DA, et al. Glia-derived D-serine controls NMDA receptor activity and synaptic memory. Cell. 2006;125(4):775–84.

27. Maniu A, Aberdeen GW, Lynch TJ, Nadler JL, Kim SO, Quon MJ, et al. Estrogen deprivation in primate pregnancy leads to insulin resistance in offspring. Journal of Endocrinology. 2016;230(2):171–83.

28. Rajkowska G, Goldman-Rakic PS. Cytoarchitectonic definition of prefrontal areas in the normal human cortex: I. Remapping of areas 9 and 46 using quantitative criteria. Cerebral Cortex. 1995;5(4):307–22.

29. Cano-Astorga N, DeFelipe J, Alonso-Nanclares L. Three-dimensional synaptic organization of layer III of the human temporal neocortex. Cerebral Cortex. 2021;31(10):4742–64.

