## Supplementary material for "Gestational Estrogen Suppression Alters Serine Racemase Expression in the Nonhuman Primate Placenta and Developing Fetal Brain": Table 1

**Figure Legend.** (Khoshravesh et al. 2026)

**Figure 1. Placental serine racemase expression increases with E2 suppression and is attenuated by E2 replacement.** (A) Schematic of the NHP experimental model. Pregnant baboons were assigned to control, letrozole, or letrozole + E2 groups from gestational day 100 through days 163–167 (term approximately 184 days), after which placental and fetal tissues were collected. (B) Representative Western blot of SR (39 kDa) and β-actin in placental lysates from control, letrozole, and letrozole + E2 groups. (C) Densitometric quantification of SR protein expression normalized to β-actin (control, $n = 5$; letrozole, $n = 6$; letrozole + E2, $n = 6$). (D) Representative immunofluorescence images of SR (green) and DAPI (blue) in placental villi from control, letrozole, and letrozole + E2 groups. (E) Quantification of SR-positive area (%) by immunofluorescence ($n = 8$ per group). Data are presented as mean ± SD; each point represents one biological replicate. $**P < 0.01$, $***P < 0.001$, $****P < 0.0001$ by one-way ANOVA followed by Bonferroni-adjusted multiple-comparison testing. Scale bars, 20 µm.

**Figure 2. Gestational estrogen suppression increases serine racemase expression in the fetal prefrontal cortex.** (A) Representative Western blot of SR (39 kDa) and β-actin in fetal prefrontal cortex lysates from control, letrozole, and letrozole + E2 groups. (B) Densitometric quantification of SR protein expression normalized to β-actin (control, $n = 7$; letrozole, $n = 4$; letrozole + E2, $n = 7$). (C) Representative immunofluorescence images of SR (green) and DAPI (blue) in layer III of the fetal prefrontal cortex from control, letrozole, and letrozole + E2 groups. (D) Quantification of SR-positive area (%) by immunofluorescence (control, $n = 6$; letrozole, $n = 4$; letrozole + E2, $n = 4$). Data are presented as mean ± SD; each point represents one biological replicate. $*P < 0.05$, $**P < 0.01$, $**P < 0.0001$ by one-way ANOVA followed by Bonferroni-adjusted multiple-comparison testing. Scale bars, 10 µm.

**Figure 3. Distribution of serine racemase immunoreactivity in human and baboon placental villi.** Representative immunofluorescence images of human placental villi (A, C, E) and placental villi from control baboons (B, D, F), stained for SR (green) and cellular markers (red): cytokeratin-7 (CK7; trophoblast marker) (A, B), vimentin (stromal/mesenchymal marker) (C, D), and glucose transporter 1 (GLUT1) (E, F). Nuclei were counterstained with DAPI (blue). Boxed regions are magnified below each panel and show the SR channel, corresponding marker, and merged image. White arrowheads indicate representative regions of apparent fluorescence overlap between SR and the corresponding markers. Scale bars, 50 µm (main images) and 10 µm (magnified insets).

**Figure 4. Distribution of serine racemase immunoreactivity in neuronal, astrocytic, and vascular compartments of the fetal baboon prefrontal cortex.** Representative immunofluorescence images of layer III of the fetal prefrontal cortex from control baboons, stained for SR (green) and cellular markers (red): doublecortin (DCX; immature neuronal marker) (A), glial fibrillary acidic protein (GFAP; astrocytic marker) (B), and CD34 (vascular endothelial marker) (C). Nuclei were counterstained with DAPI (blue). Each panel shows the SR channel, corresponding cellular marker, merged image, and a magnified view of the boxed region. White arrowheads indicate representative regions of apparent fluorescence overlap between SR and the corresponding markers. Scale bars, 20 μm (main images) and 5 μm (magnified images).
